# The voxels fell in synchronicity with the score: The neural basis of parasocial relationships

**DOI:** 10.64898/2026.12.01.770442

**Authors:** Kira N. Noad, Timothy J. Andrews

## Abstract

Despite the ubiquity of parasocial relationships in contemporary media culture, the extent to which the underlying neural mechanisms involve systems involved in real social relationships remains unclear. Here, we investigated how parasocial attachment modulates neural responses during naturalistic viewing. Fans of Taylor Swift (Swifties, n=27) and neutral participants (Non-Swifties, n=26) underwent fMRI while watching a 14-minute audiovisual compilation of interviews and live performances involving Taylor Swift. Swifties demonstrated substantially greater artist knowledge, stronger parasocial relationship scores, higher music preference, and more distinct emotional responses to her music. Neural responses were more synchronised across Swifties compared to Non-Swifties in a distributed network of regions involved in person knowledge, social cognition, and autobiographical memory, including the medial prefrontal cortex, superior temporal gyrus and cingulate cortex. The neural response within these regions was modulated by the magnitude of the individual’s parasocial relationship. Moreover, we showed that similarity in music preference predicted shared neural responses in left superior temporal lobe, whereas similarity in emotional responses to music predicted shared neural activity across right superior temporal lobe, frontal, limbic, and subcortical networks previously implicated in music-evoked reward and affect. Together, these findings demonstrate that parasocial relationships establish shared neural representations of the celebrity that synchronise top-down processing among fans, recruiting the same distributed neural systems that support real-world person knowledge.

## Introduction

Sustained exposure to public figures through broadcast media, popular music, and social media platforms can result in the formation of parasocial relationships (Horton and Wohl, 1956; Rubin et al., 1985; Giles, 2002). In these relationships, people develop a sense of intimacy, affection, and connection with celebrities who remain unaware of their existence (Greenwood and Long, 2009; Cohen, 2018; Liebers and Schramm, 2019; Hoffner and Bond, 2022). Despite the increasing prevalence of parasocial relationships across contemporary media culture, little is known about the neural underpinnings and the extent to which they engage the same processes that are involved in social relationships (Anzellotti & Young, 2020; Deen et al., 2023; Broom et al., 2021; Jain & Schiller, 2026).

Music provides a particularly powerful context in which to study parasocial engagement. Listening to music engages distributed neural networks involved in auditory perception, emotion, reward, and memory (Peretz and Coltheart, 2003; Zatorre and Salimpoor, 2013; Koelsch, 2014). Responses to music are strongly influenced by familiarity and personal associations with preferred artists (Schulkind, Hennis and Rubin, 1999; Janata, 2009) and poignant songs can induce strong emotional responses in fans (Salimpoor et al., 2013; Ferreri et al., 2019). As a result, musicians often become central figures in parasocial relationships, making them a good model for investigating how celebrity attachment influences neural responses (DeNora, 2000; Stever, 2011).

Recent advances in naturalistic paradigms have provided new tools with which to examine the neural basis of parasocial relationships. Rather than relying on simplified laboratory tasks, naturalistic paradigms present participants with dynamic audiovisual stimuli that more closely approximate everyday media consumption, enabling the study of brain responses to complex real-world experiences (Redcay and Moraczewski, 2020; Jääskeläinen et al., 2021). Such approaches are particularly valuable for the study of social relationships, where simplistic laboratory paradigms struggle to capture the richness of long-term human relationships. One widely used approach within this framework is intersubject correlation (ISC), which quantifies the degree to which neural responses are synchronised across individuals exposed to the same stimulus (Hasson et al., 2004). ISC can reveal differences in the ability to understand and interpret events, with individuals who perceive or interpret a stimulus in a similar way showing greater neural synchrony (Hasson et al., 2010; Chen et al. 2017; Baldassano et al. 2018). These differences allow group-level comparisons, which can reveal how shared cultural identities and social experiences shape brain activity (Andrews et al., 2019; Leong et al., 2020; van Baar et al., 2021; Noad et al., 2024; 2025).

The present study uses this framework to ask how parasocial relationships shape neural responses to a celebrity. We focused on Taylor Swift, whose fans, known as Swifties, are characterised by high levels of parasocial engagement (Wilkinson, 2019; Driessen, 2022; Zafina and Sinha, 2024). Participants who identified as Swifties and participants who reported neutral attitudes toward the artist (Non-Swifties) underwent fMRI while watching a compilation of interviews and live performances. The naturalistic approach used in this study allowed us to capture the richness and complexity associated with real-world parasocial relationships. A key feature of our paradigm was that the stimulus was the same for all participants. Comparing neural responses across these groups allowed us to investigate how fandom, parasocial engagement and music preference modulates neural responses in the brain during naturalistic viewing. Our core aim was to determine whether parasocial relationships engage the same neural mechanisms as real-world relationships.

## Methods

### Participants

We recruited 2 groups of participants: (1) Swifties - devoted fans of Taylor Swift, and (2) Non-Swifties - participants who were neutral towards Taylor Swift. A total of 53 participants took part in the study. There were 27 participants in the Swiftie condition (median age: 20 years, age range: 19-29, 5 male) and 26 participants in the Non-Swiftie condition (median age: 20.5 years, age range: 18-26, 3 male & 1 non-binary). All participants reported that they were neurologically healthy and had normal or corrected-to-normal vision. Written informed consent was obtained from all participants and the study protocol was approved by the York Neuroimaging Centre Ethics Committee. The sample size was determined *a priori* based on previous fMRI studies using naturalistic stimuli and similar analysis methodologies (Chen et al., 2017; Finn et al., 2018; Andrews et al., 2019; Noad et al., 2024; 2025).

### Behavioural Measures

#### Taylor Swift Knowledge

Participants were assessed on their general knowledge of Taylor Swift using a 20-item multiple choice questionnaire. This questionnaire included questions about Taylor Swift’s personal life and music, such as “How old was Taylor Swift when she first started to play guitar?” and “What was the last song Taylor performed at the Eras tour?” (Suppl. Table 1). Each item had four answers to choose from.

#### Parasocial Relationship

Participants were assessed on the level of parasocial relationship to Taylor Swift using the Celebrity-Persona Parasocial Interaction Scale (CPPI; Bocarnea & Brown, 2007). The CPPI includes 20 items with a Likert five-level scale ranging from strongly disagree to strongly agree. Participants are required to rank how much they agree with each given statement, for example, “Taylor Swift makes me feel as if I am with someone I know well”. Many parasocial interaction scales measure the strength of parasocial relationships developed specifically through TV watching. A benefit of the CPPI is that it measures parasocial relationships with celebrities whose exposure exceeds TV watching, making it well-suited to measure the relationship Swifties have with Taylor Swift. The CPPI has been shown to have high reliability and validity (Bocarnea & Brown, 2007).

#### Music Preference and Emotional Response

The movie stimuli used in the fMRI scan included clips of 9 Taylor Swift songs (Supplementary Table 2). After the scan session, participants listened to these 9 song clips (mean clip length: 66.1s). After each clip, participants were required to rate how much they liked the song clip on a scale of 1 to 9, with 1 being strongly dislike, 5 being neutral, and 9 being strongly like. Participants also reported the intensity of their emotional response to each song using the Geneva Emotional Music Scale (GEMIAC; Coutinho & Scherer, 2014). The GEMIAC is a reliable measurement of music-induced affect and requires the participant to rate how intensely they experience 14 different emotions on a scale of 1 (not at all) to 5 (very much) for a given piece of music. These emotions are frequently reported in empirical investigations of musically induced affect, for example, “moved, touched”, and “energetic, lively”. Importantly, participants were instructed to report how the piece of music makes them feel, as opposed to what emotion they believe the music is trying to express.

### Taylor Swift Movie

Participants watched an audio-visual movie containing a compilation of clips of Taylor Swift while neural activity was recorded using fMRI. The clips contained interviews, documentaries, and live performances of Taylor Swift. Performances of nine unique Taylor Swift songs were included from the Eras Tour (one song from each “era”). The movie was projected onto an in-bore screen at a distance of 57 cm from the participant with the image subtending approximately 38.7 × 22.3 degrees of visual angle. The movie was a total of 14 minutes 0 seconds, composed of 18 distinct clips ranging in length from 25-60 seconds with a mean length of 45.8 seconds. The movie was presented using PsychoPy (Pierce et al., 2019). Accompanying audio was delivered through MRI-compatible audio headphones and a short volume check was conducted before the Taylor Swift movie scan to ensure participants could hear the stimulus above the scanner noise.

### fMRI Data Acquisition

Scanning was conducted using a 3T Siemens Magnetom Prisma MRI scanner equipped with a 64-channel phased array head coil at York Neuroimaging Centre. Functional data were acquired using a gradient-echo echo-planner imaging (EPI) sequence from 60 axial slices (TR = 2 s, TE = 30 ms, FOV = 240 x 240 mm, matrix size = 80 x 80, voxel dimensions = 3 x 3 x 3 mm, slice thickness = 3 mm, flip angle = 80°, phase encoding direction = anterior to posterior, multiband acceleration factor = 2). Additionally, T1-weighted structural images were acquired from 176 sagittal slices (TR = 2300 ms, TE = 2.26ms, matrix size = 256 x 256, voxel dimensions = 1 x 1 x 1 mm, slice thickness = 1 mm, flip angle = 8°). Field maps were collected from 60 slices (TR = 554 ms, short TE = 4.90 ms, long TE = 7.38 ms, matrix size = 80 x 80, voxel dimensions = 3 x 3 x 3 mm, slice thickness = 3 mm, flip angle = 60°).

Functional data were preprocessed using FSL’s FEAT v6.0 (Jenkinson et al., 2012). Preprocessing steps included motion correction using MCFLIRT (Jenkinson et al., 2002), temporal high-pass filtering (Gaussian-weighted least squares straight line fittings, sigma = 50s), and slice timing correction. Spatial smoothing was applied with a 6mm FWHM Gaussian kernel. Non-brain material was removed using the Brain Extraction Tool (BET; Smith, 2002). Boundary-based registration was used to register functional data to a high-resolution T1-anatomical image (Greve & Fischl, 2009), which were then normalised to the standard MNI152 brain template using non-linear registration computed with FNIRT (Andersson et al., 2010). Field maps were incorporated to correct for distortions in functional images during this registration step.

### Intersubject Correlation

To determine which regions of the brain demonstrated differences in neural response between Swifties and Non-Swifties, we measured inter-subject correlations (ISC) in neural response across participants within each group during the Taylor Swift movie. To compute the ISCs, timeseries from each voxel were converted to percent signal change, and 6 head motion parameters were regressed out. The resulting time series were then correlated (Pearson’s *r*) with other participants in the same group using a leave-one-out approach. Specifically, for each participant, the timeseries of each voxel was correlated with the average timeseries of the group (N–1) in each corresponding voxel. A Fisher’s *z* transform was applied to the correlations.

Due to the inherent correlation structure across ISC values, non-parametric tests are preferred (Nastase et al., 2019). Therefore, to compare the Swifties and Non-Swifties, a permutation test was run to assess the significance of the group differences in ISCs. To do this, the group assignment of participants was randomised 10000 times to create a null distribution of the difference in correlation values between groups for each voxel (BrainIAK; Kumar et al., 2021). This null distribution was used to calculate significance for the observed ISC value in each voxel. Whole-brain *p*-statistic maps were created from this, showing voxels with significantly greater ISC for Swifties compared to Non-Swifties, and vice versa, based on the null distribution. These whole-brain maps were then cluster corrected for multiple comparisons using an initial cluster forming threshold of -log_10_(*p*) > 2 (*p* < .01) and a cluster significance threshold of *p* < .05.

### Intersubject Representational Similarity Analysis

Next, we wanted to test whether individual behavioural performance related to neural response. Here, we compared similarity in behavioural performance between participants to similarity in neural response. Specifically, we wanted to see whether similarity in parasocial relationship score, music preference, and emotional response to music would relate to similarity in neural response. To do this, we conducted a voxel-wise intersubject representation similarity analysis (IS-RSA) (Kriegeskorte et al., 2006, 2008; Nguyen, Vanderval & Hasson, 2019) between pairwise similarity in the behavioural measures with the pairwise intersubject correlations during the Taylor Swift video.

To create matrices of behavioural similarity, we used a nearest neighbours model, which assumes that participants with more similar scores should be more similar to each other regardless of absolute position on the scale. This was done by correlating the item-wise scores on the behavioural scales for each combination of participants. Calculating intersubject similarity using these multivariate rather than single scalar summary scores has been shown to create a richer representational space (Chen et al., 2020). This intersubject behavioural representational space was calculated separately for the parasocial relationship score, music preference, and emotional response to music, creating three matrices of behavioural similarity (each matrix being nSubjects by nSubjects).

To create a matrix of neural similarity, the time-course of response in one voxel in one participant was correlated with the time-course of response in the corresponding voxel in another participant. This was repeated for all combinations of participants, and across all voxels, to create a matrix of neural similarity in each voxel of the brain (each matrix being nSubjects by nSubjects).

To assess whether similarity in behavioural response relates to similarity in neural response, we then calculated Spearman’s *r* between the neural similarity matrix and behavioural similarity matrix for each voxel in the brain. A significant correlation suggests that a more similar behavioural profile relates to a more similar neural response in that voxel. Statistical significance for the IS-RSA was assessed using a permutation test. The rows and columns of the behavioural similarity matrices were randomly shuffled, and these shuffled matrices were correlated with the neural similarity matrix for each voxel in the brain. The shuffling was repeated 5000 times to create a null distribution of 5000 values for the null hypothesis that there is no relationship between behavioural similarity and neural similarity, which was used to calculate whole brain significance maps.

### Transparency and Openness

Data will be available on OpenNeuro: [link] and analysis code is available on Zenodo: https://doi.org/10.5281/zenodo.24310424. Materials are available at request. The study was not preregistered.

## Results

### Parasocial Relationship with Taylor Swift

Our first aim was to determine how parasocial relationships shape the neural response during natural viewing of a celebrity. We compared the scores on Taylor Swift knowledge quiz and Celebrity-Persona Parasocial Interaction Scale between Swifties and Non-Swifties (Fig. 2a). As expected, the Swiftie group (M = 16.0) had significantly higher scores than Non-Swifties (M = 6.7), demonstrating a greater knowledge of Taylor Swift (*t*(51.3) = 13.7, *p* < .001, Cohen’s *d* = 3.73). Next, we asked whether Swifties had a stronger parasocial relationship with Taylor Swift compared to Non-Swifties. Again, the Swiftie group (M = 74.3) had significantly greater parasocial relationship scores compared to the Non-Swiftie group (M = 34.7), indicating a stronger parasocial relationship (*t*(51.9) = 16.3, *p* < .001, Cohen’s *d* = 4.45).

**Figure 1.**
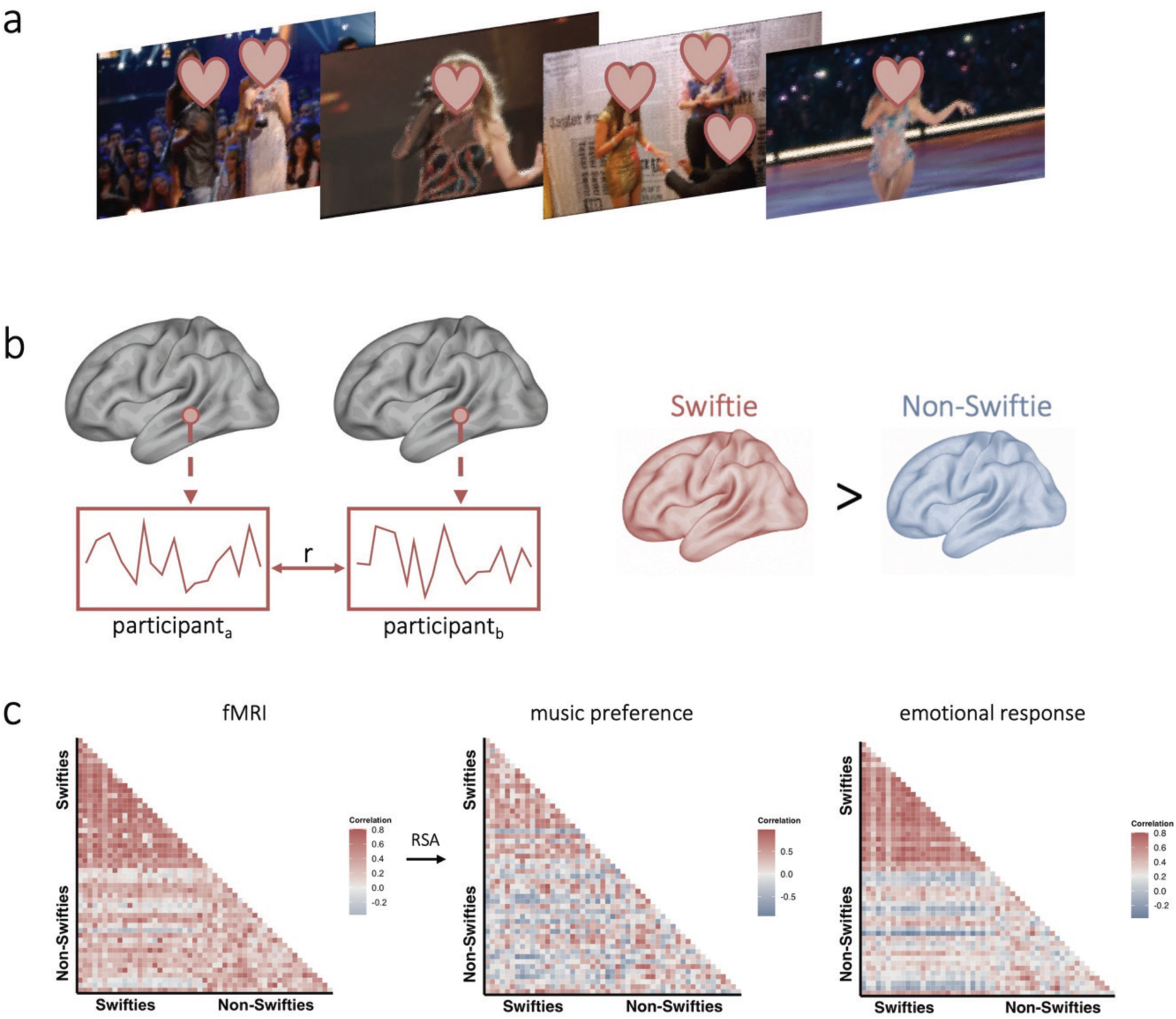
Experimental design. **a**) Participants viewed a 14-minute video of clips of Taylor Swift, including live performances and interviews, while neural response was recorded in fMRI. Images altered to comply with bioRxiv policy. **b**) Intersubject correlation (ISC) was used to quantify neural similarity between participants during the Taylor Swift video. The ISC was compared in Swifties and Non-Swifties. **c**) A representational similarity analysis (RSA) was then used to relate the neural similarity matrix with corresponding behavioural similarity matrices (music preference, emotional response).

**Figure 2.**
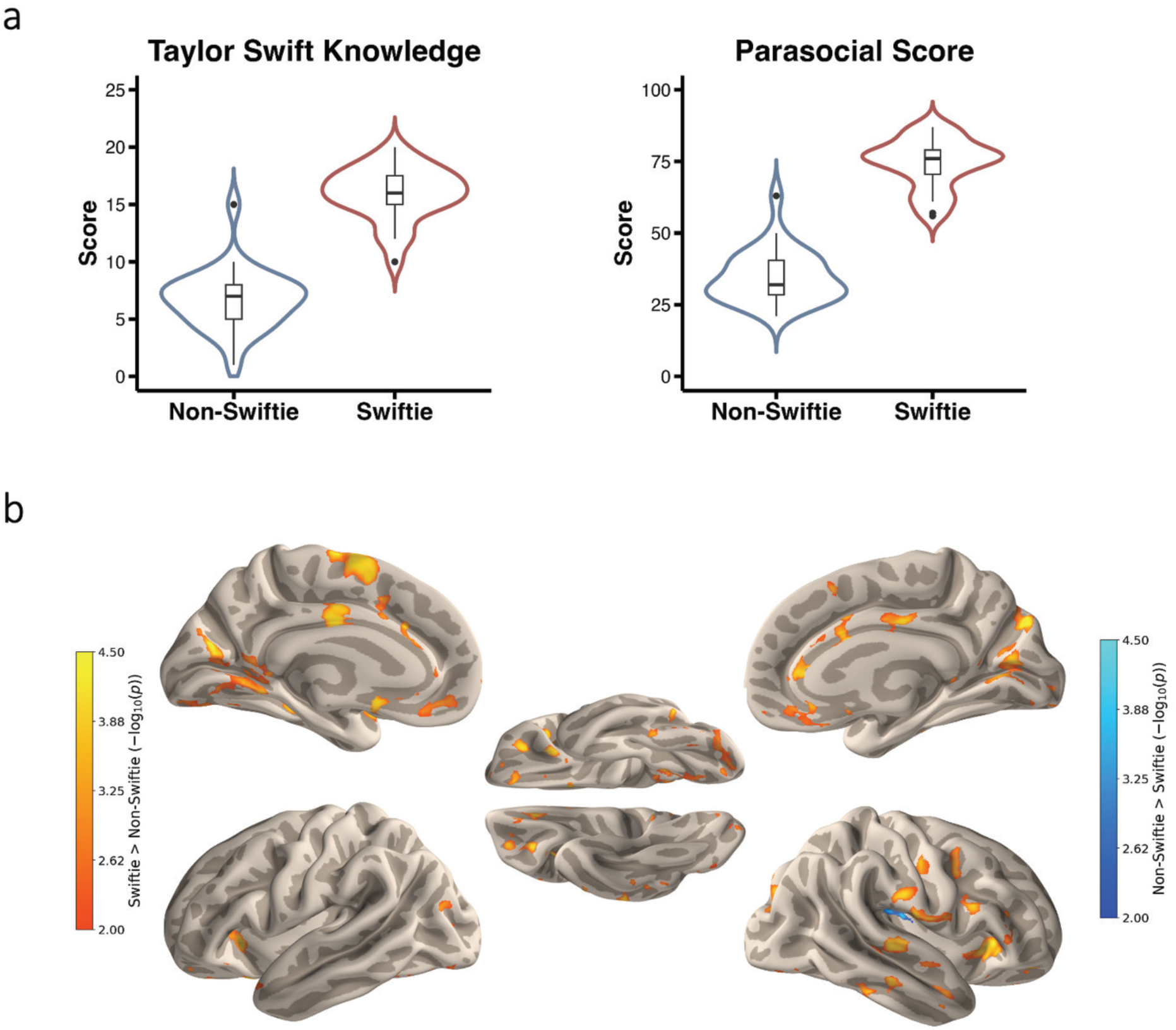
Group differences in the behavioural and neural response between Swifties and Non-Swifties. **a**) Swifties showed greater knowledge and had a higher parasocial score when compared to Non - Swifties. **b**) ISC differences between Swifties and Non-Swifties. Regions in the frontal, temporal and parietal lobes exhibited higher ISC in Swifties compared to Non-Swifties (red-orange colours). In contrast, relatively few voxels in the insula and operculum showed greater ISC in Non-Swifties compared to Swifties (blue colours).

To investigate the brain’s response to Taylor Swift in Swifties, we compared differences in intersubject correlation (ISC) between Swifties and Non-Swifties while they viewed a movie of Taylor Swift. A whole brain analysis showed that higher ISCs in Swifties compared to Non-Swifties were evident across the brain (Fig. 2b, Table 1). In contrast, we found on a limited number of voxels had higher ISCs in Non-Swifties compared to Swifties (Table 2). This shows that despite being shown the same naturalistic stimulus, the neural response was more aligned in Swifties than Non-Swifties. The greater ISCs in Swifties were found in regions of the occipital, temporal, parietal and frontal lobe, suggesting that the parasocial relationships influence the perceptual processing as well as cognitive appraisal of the naturalistic stimulus.

**Table 1.**
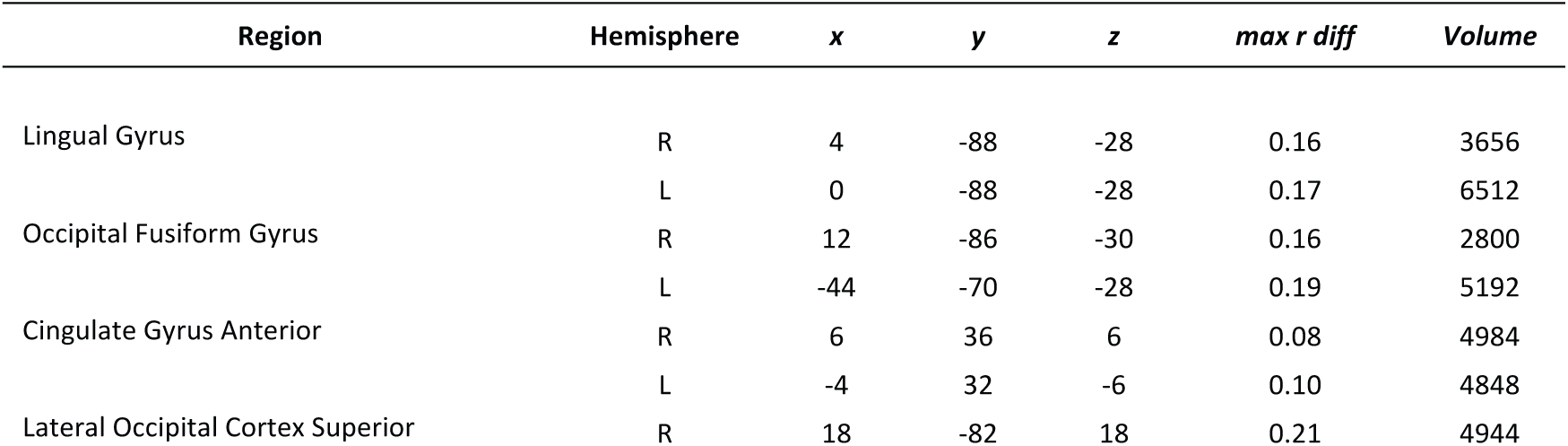
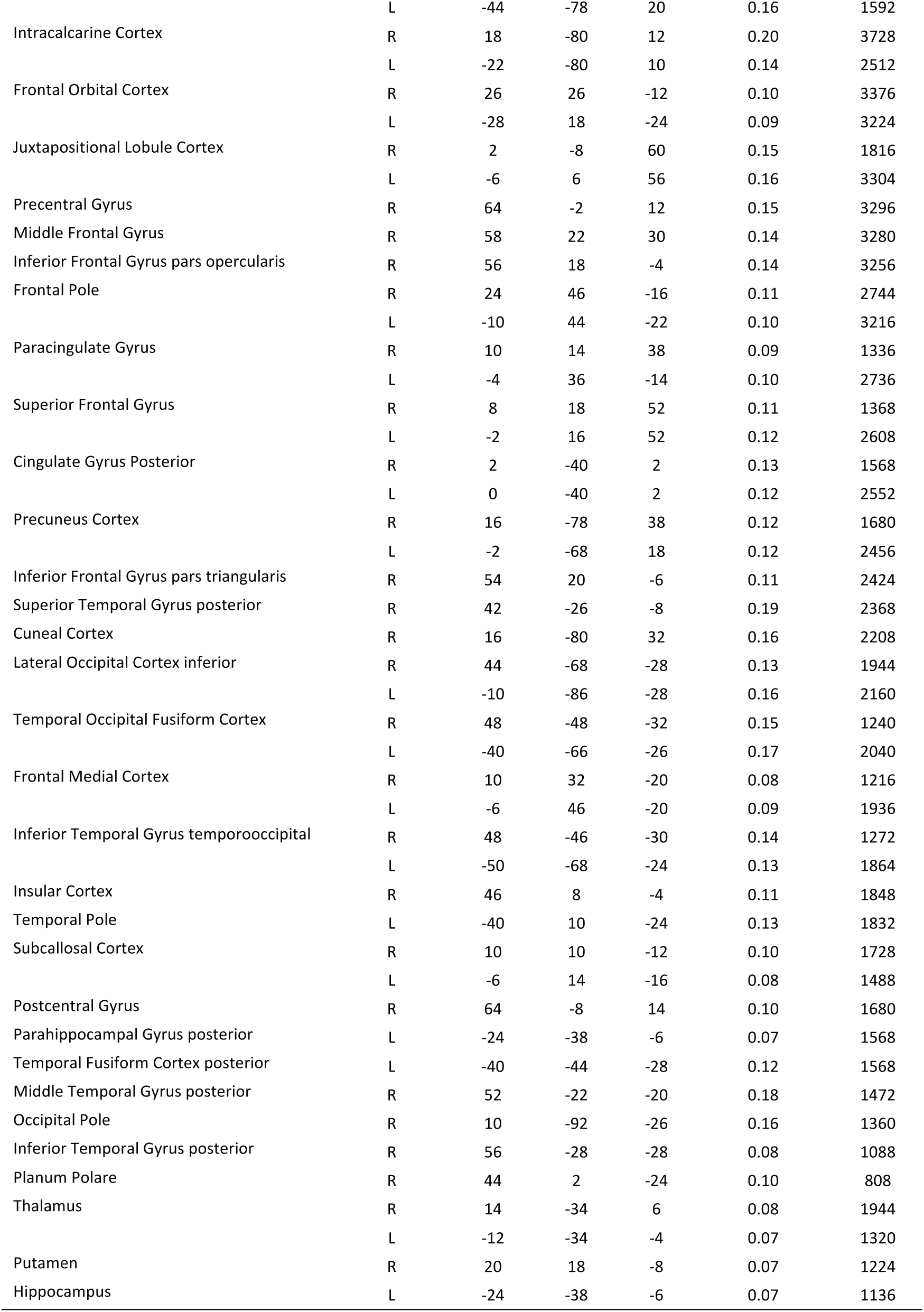
Overlap of significant Swiftie > Non-Swiftie ISCs with regions in the Harvard Oxford brain atlas. Only regions with an overlap of 100 voxels or more are included.

**Table 2.** Overlap of significant Non-Swiftie > Swiftie ISCs with regions in the Harvard Oxford brain atlas. There are no regions with an overlap of 100 voxels or more. Regions with an overlap of 25 voxels or more have been included.

| **Region** | **Hemisphere** | ***x*** | ***y*** | ***z*** | ***max r diff*** | ***Volume*** |
|---|---|---|---|---|---|---|
| Insular Cortex | R | 34 | -14 | 12 | 0.06 | 704 |
| Central Opercular Cortex | R | 38 | 2 | 18 | 0.07 | 512 |
| Supramarginal Gyrus posterior | R | 34 | -42 | 32 | 0.08 | 416 |
| Parietal Operculum Cortex | R | 32 | -24 | 22 | 0.06 | 336 |
| Superior Parietal Lobule | R | 30 | -46 | 32 | 0.08 | 200 |

To more directly determine the link between parasocial interactions and neural responses in the brain, we asked whether similarities in the level of parasocial relationship among Swifties could explain the pattern of response across the brain. Significant positive correlations were found bilaterally across the brain in temporal, frontal and subcortical regions (red/yellow Fig. 3) that show some overlap with the group difference ISC analysis (see Fig. 2). This RSA approach provides a more direct test of neural responses that are related to parasocial relationship.

**Figure 3.**
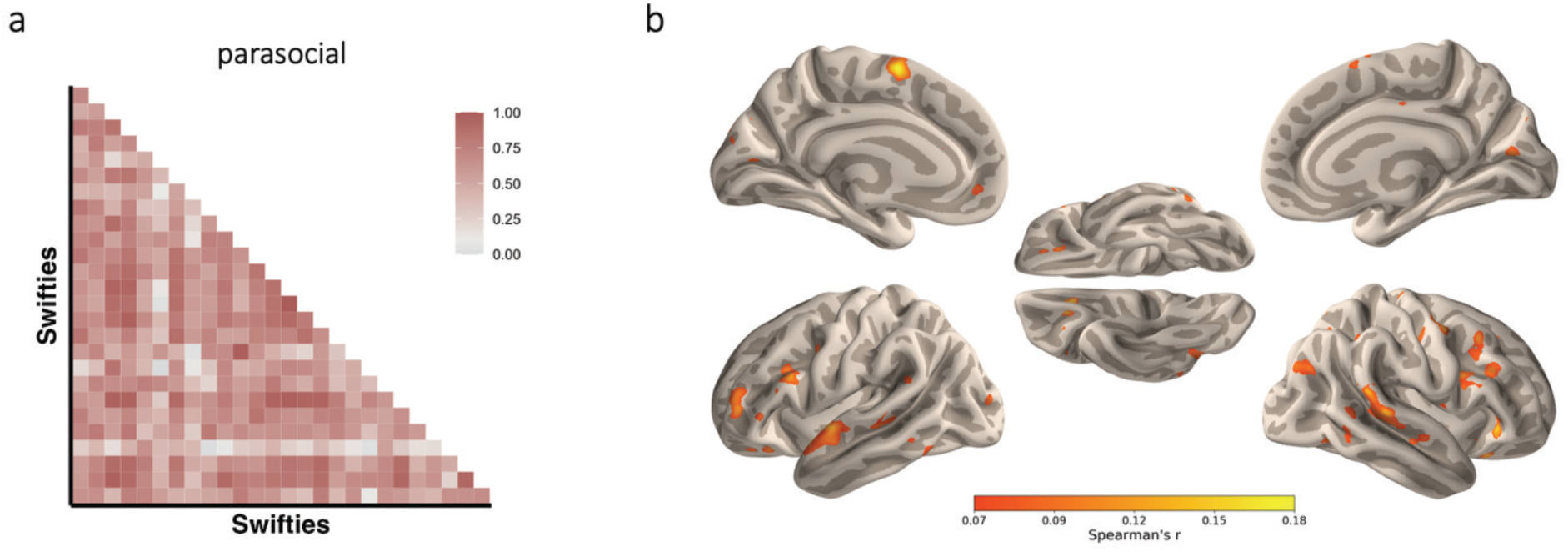
**a**) Similarity in parasocial relationship to Taylor Swift among Swifties. **b**) The parasocial matrix was significantly correlated with ISC matrix in the right temporal, frontal and subcortical regions. Thresholded at -log10(p) > 2 (p < .01).

### Response to Taylor Swift’s Music

We next investigated whether Swifties showed a greater preference and emotional response to Taylor Swift songs (Fig. 4). There was a significantly higher preference score in Swifties compared to Non-Swifties (*t*(45.4) = 10.4, *p* < .001, Cohen’s *d* = 2.89). Swifties were also more consistent in their preference ratings than Non-Swifties (mean correlation Swifties: .261, mean correlation Non-Swifties: .084, *t*(630.4) = 6.1, *p* < .001, *d* = .48).

**Figure 4.**
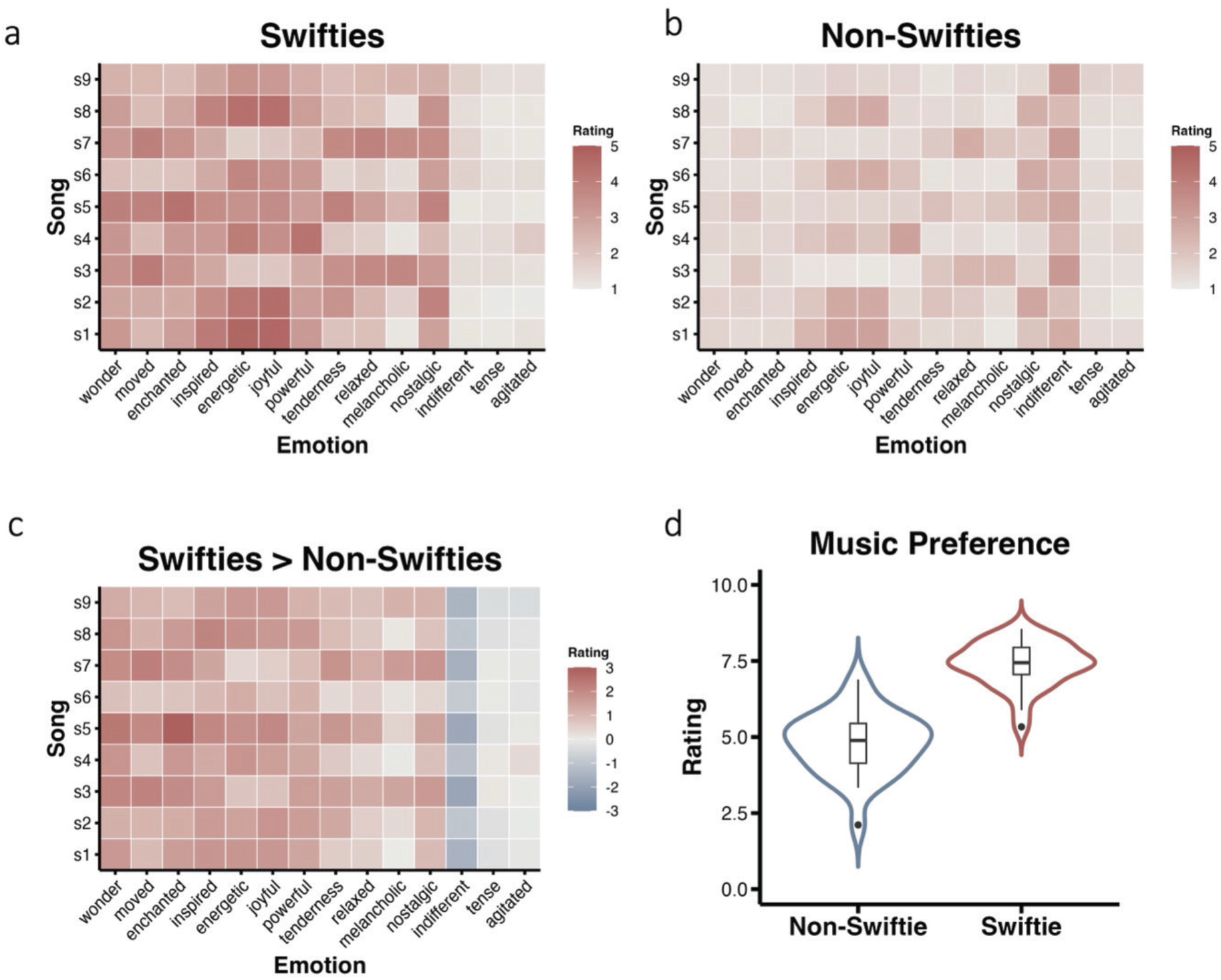
Emotional responses to Taylor Swift songs in **a**) Swifties and **b**) Non-Swifties. **c**) Swifties showed a greater emotional response than Non-Swifties across all positive emotions, whereas Non-Swifties showed greater negative emotions. **d**) Swifties also showed a higher preference for Taylor Swift songs compared to Non-Swifties.

We next asked whether the emotional response to Taylor Swift’s music differed between Swifties and Non-Swifties. Participants were asked to rate songs on the emotional response. A mixed 2 x 2 (Group * Emotion) ANOVA showed significant main effects of Group (F(1,51) = 64.5, *p* < .001) and Emotion (F(4.5,228.4) = 51.2, *p* < .001). There was also a significant interaction of Group and Emotion (F(4.5,228.4) = 44.4, *p* < .001). Post-hoc analyses revealed that Swifties had significantly greater ratings for: wonder, moved, enchanted, inspired, energetic, joyful, powerful, tenderness, relaxed, melancholic and nostalgic (all *p* < .001). Non-Swifties had a significantly greater rating of indifference compared to Swifties (*p* < .001). No differences between groups were found for tense or agitated (*p* > .050). Swifties were also more similar in their emotion ratings than Non-Swifties (mean correlation Swifties: .588, mean correlation Non-Swifties: .278, *t*(561.7) = 26.8, *p* < .001, *d* = 2.15).

Next, we asked how preference ratings for Taylor Swift’s music were reflected in the neural response. We measured the similarity in music preference for all combinations of participants. This intersubject music preference matrix was then compared with the neural ISC matrices in all voxels in the brain. A significant positive correlation was found in the left temporal lobe (Fig. 5a), particularly in anterior regions of the superior temporal gyrus (Table 3).

**Figure 5.**
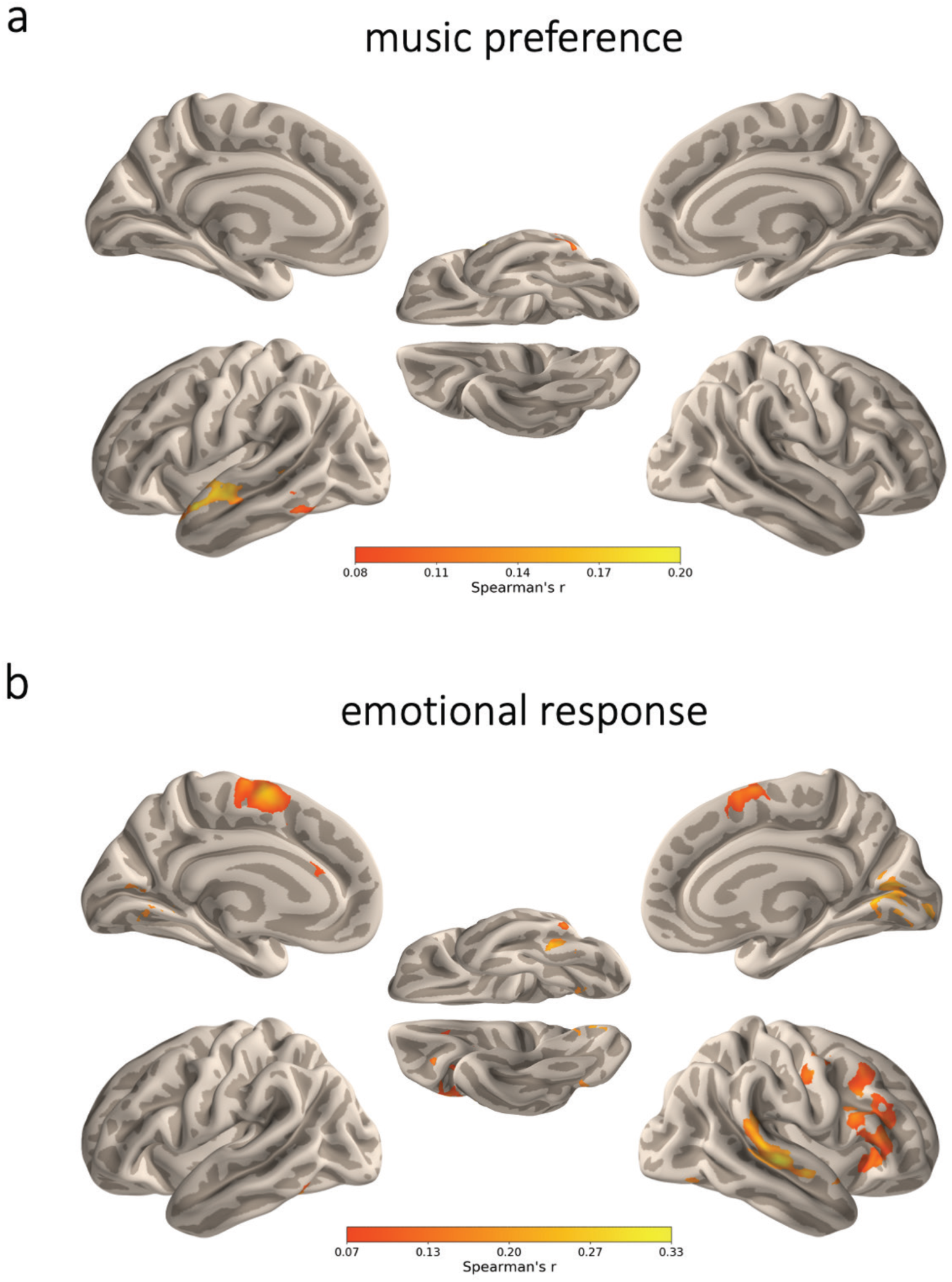
**a**) Similarity in preference for Taylor Swift songs was significantly correlated with similarity in neural response in the left temporal lobe. **b**) Similarity in emotional response to Taylor Swift songs was significantly correlated with similarity in neural response in right temporal lobe, frontal lobe and limbic regions. Cluster correction for multiple comparisons using an initial cluster forming threshold of -log10(p) > 2 (p < .01) and a cluster significance threshold of p < .05.

**Table 3.** Overlap of significant correlations between similarity in music preference and similarity in neural response with the Harvard-Oxford brain atlas. Only regions with an overlap of 100 voxels or more are included.

| **Region** | **Hemisphere** | ***x*** | ***y*** | ***z*** | ***max r*** | ***Volume*** |
|---|---|---|---|---|---|---|
| Superior Temporal Gyrus posterior | L | -46 | -14 | -14 | 0.22 | 1768 |
| Temporal Pole | L | -48 | 16 | -22 | 0.21 | 1528 |
| Middle Temporal Gyrus posterior | L | -60 | -12 | -12 | 0.20 | 1504 |
| Superior Temporal Gyrus anterior | L | -58 | 0 | -14 | 0.21 | 1304 |
| Occipital Fusiform Gyrus | L | -40 | -72 | -26 | 0.16 | 1296 |
| Inferior Temporal Gyrus temporooccipital | L | -54 | -46 | -16 | 0.14 | 1232 |
| Middle Temporal Gyrus temporooccipital | L | -60 | -46 | -14 | 0.13 | 944 |

Next, we asked how the emotional response to music is represented in the neural response during naturalistic music listening. The similarity in the emotional response to Taylor Swift songs was correlated for each pair of participants generating an intersubject similarity matrix. This was then compared to the neural ISC matrices for each voxel in the brain. Significant positive correlations between emotional response and neural response were found in right temporal lobe, frontal lobe and limbic regions (Fig. 5b, Table 4).

**Table 4.**
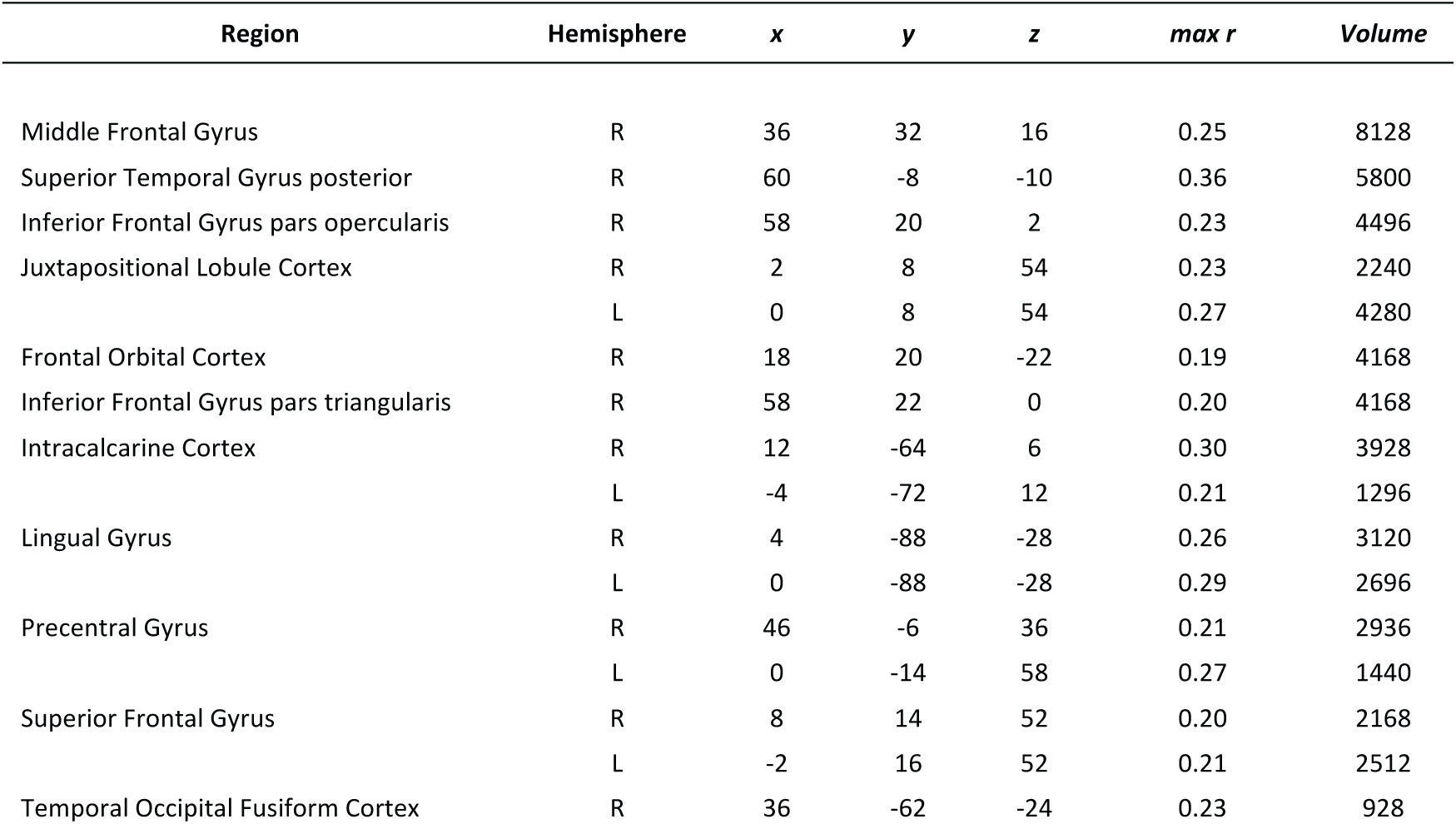
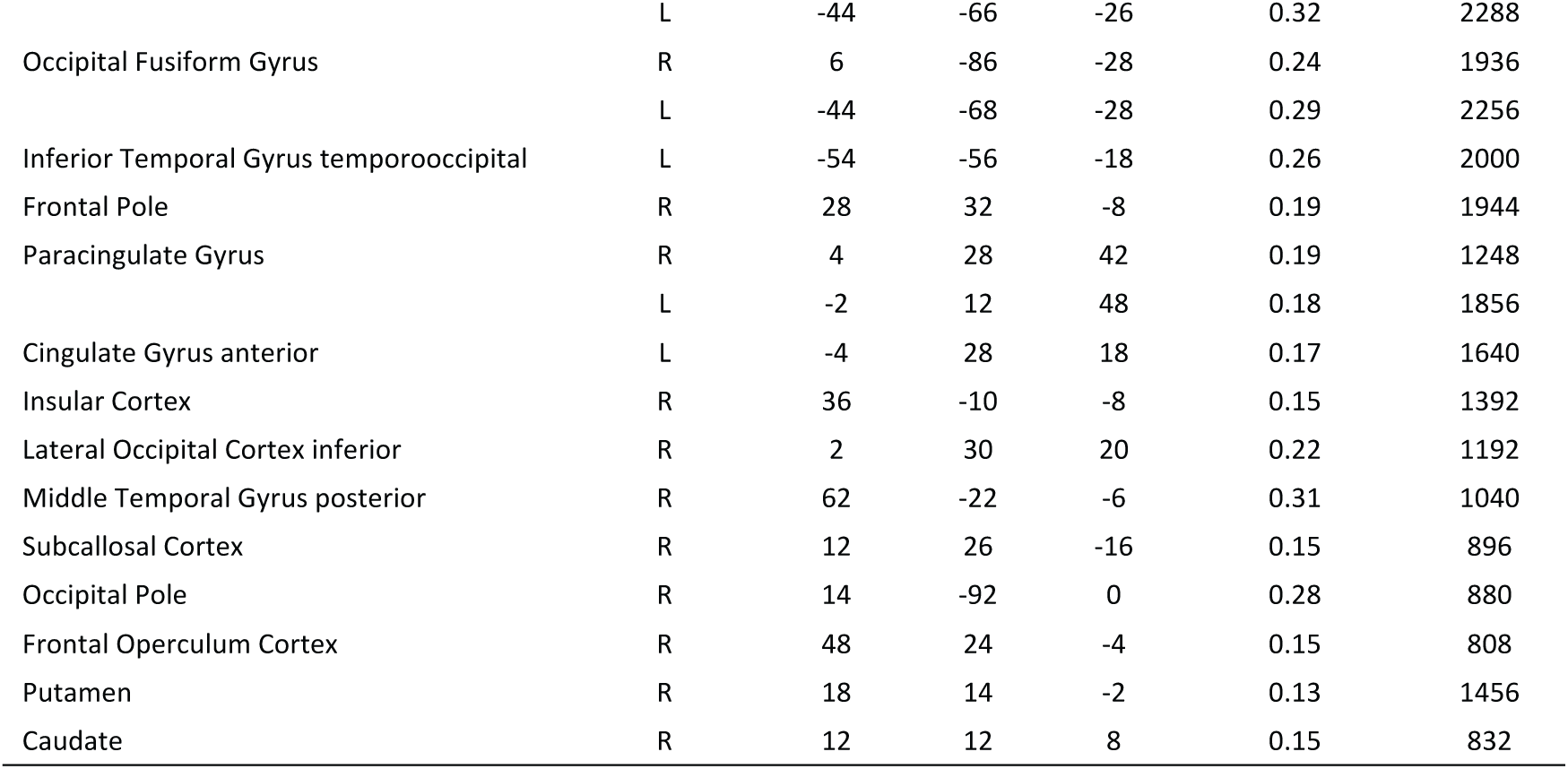
Overlap of significant correlations between similarity in emotional response and similarity in neural response with the Harvard-Oxford brain atlas. Only regions with an overlap of 100 voxels or more are included.

| **Region** | **Hemisphere** | ***x*** | ***y*** | ***z*** | ***max r*** | ***Volume*** |
|---|---|---|---|---|---|---|
| Middle Frontal Gyrus | R | 36 | 32 | 16 | 0.25 | 8128 |
| Superior Temporal Gyrus posterior | R | 60 | -8 | -10 | 0.36 | 5800 |
| Inferior Frontal Gyrus pars opercularis | R | 58 | 20 | 2 | 0.23 | 4496 |
| Juxtapositional Lobule Cortex | R | 2 | 8 | 54 | 0.23 | 2240 |
|  | L | 0 | 8 | 54 | 0.27 | 4280 |
| Frontal Orbital Cortex | R | 18 | 20 | -22 | 0.19 | 4168 |
| Inferior Frontal Gyrus pars triangularis | R | 58 | 22 | 0 | 0.20 | 4168 |
| Intracalcarine Cortex | R | 12 | -64 | 6 | 0.30 | 3928 |
|  | L | -4 | -72 | 12 | 0.21 | 1296 |
| Lingual Gyrus | R | 4 | -88 | -28 | 0.26 | 3120 |
|  | L | 0 | -88 | -28 | 0.29 | 2696 |
| Precentral Gyrus | R | 46 | -6 | 36 | 0.21 | 2936 |
|  | L | 0 | -14 | 58 | 0.27 | 1440 |
| Superior Frontal Gyrus | R | 8 | 14 | 52 | 0.20 | 2168 |
|  | L | -2 | 16 | 52 | 0.21 | 2512 |
| Temporal Occipital Fusiform Cortex | R | 36 | -62 | -24 | 0.23 | 928 |
|  | L | -44 | -66 | -26 | 0.32 | 2288 |
| Occipital Fusiform Gyrus | R | 6 | -86 | -28 | 0.24 | 1936 |
|  | L | -44 | -68 | -28 | 0.29 | 2256 |
| Inferior Temporal Gyrus temporooccipital | L | -54 | -56 | -18 | 0.26 | 2000 |
| Frontal Pole | R | 28 | 32 | -8 | 0.19 | 1944 |
| Paracingulate Gyrus | R | 4 | 28 | 42 | 0.19 | 1248 |
|  | L | -2 | 12 | 48 | 0.18 | 1856 |
| Cingulate Gyrus anterior | L | -4 | 28 | 18 | 0.17 | 1640 |
| Insular Cortex | R | 36 | -10 | -8 | 0.15 | 1392 |
| Lateral Occipital Cortex inferior | R | 2 | 30 | 20 | 0.22 | 1192 |
| Middle Temporal Gyrus posterior | R | 62 | -22 | -6 | 0.31 | 1040 |
| Subcallosal Cortex | R | 12 | 26 | -16 | 0.15 | 896 |
| Occipital Pole | R | 14 | -92 | 0 | 0.28 | 880 |
| Frontal Operculum Cortex | R | 48 | 24 | -4 | 0.15 | 808 |
| Putamen | R | 18 | 14 | -2 | 0.13 | 1456 |
| Caudate | R | 12 | 12 | 8 | 0.15 | 832 |

## Discussion

While parasocial relationships are widespread in modern culture, it is unclear whether they engage the same brain processes involved in real interpersonal relationships. Here, we test this by investigating how neural processing during naturalistic viewing is shaped by a parasocial relationship. Fans of Taylor Swift (Swifties) demonstrated substantially greater knowledge of the Taylor Swift, stronger parasocial relationship scores, and more intense emotional responses to her music than neutral participants. The central question was whether these differences in parasocial attachment would cause individuals to align in how they perceived, interpreted, and emotionally responded to a naturalistic stimulus centring Taylor Swift. By comparing brain response between individuals using intersubject correlation, we found that Swifties showed markedly greater neural synchrony than Non-Swifties across a range of brain regions involved in person knowledge and social cognition. Furthermore, the neural response in these regions was modulated by the level of parasocial relationship. We propose that this reflects a shared, stable representation of Taylor Swift that fans have built through sustained exposure, which mirrors the neural processing found in real interpersonal relationships. This representation synchronises top-down processing during viewing, to produce more aligned neural dynamics across individuals. In contrast, participants without a parasocial bond lack a coherent model of the person, which leads to more variable and idiosyncratic neural responses to the same stimulus.

Social cognition relies on a distributed network of brain regions that supports the perception, evaluation, and memory of other people (Anzellotti and Young, 2020; Deen et al., 2023). Our study shows that parasocial relationships engage the same neural systems involved in real-life, established social relationships (Jain and Schiller, 2026), even in the absence of reciprocal interactions. For example, the medial prefrontal cortex (MPFC), which showed greater synchrony in Swifties, is important for evaluating the social significance of other people (Mitchell et al., 2004; Gobbini and Haxby, 2007; Frith and Frith, 2012). The engagement of these regions during naturalistic viewing of Taylor Swift in Swifties demonstrates that parasocial relationships involve processes that closely resemble real interpersonal relationships. Our finding that attachment strength predicts shared neural representations extends evidence that parasocial relationships recruit MPFC systems for person knowledge and mentalizing (Broom et al., 2021; Broom and Wagner, 2023). It also provides new support for accounts that characterise parasocial relationships as involving the construction of rich internal models of the media figure (Horton and Wohl, 1956; Giles, 2002).

Regions involved in autobiographical memory and episodic retrieval, such as the posterior cingulate cortex, precuneus and hippocampus (Rugg et al., 2002; Buckner et al., 2008; Kovacs, 2020), also showed greater neural synchrony in Swifties. This is consistent with findings that show music strongly activates autobiographical memory, particularly when associated with personally significant periods of life (Schulkind et al., 1999; Janata, 2009). For Swifties, watching and listening to Taylor Swift is likely to trigger a rich network of personal memories and associations tied to specific songs, albums, and life events, producing more consistent and synchronised patterns of activity in memory-related regions.

The temporal lobe has been consistently implicated in the recognition of familiar individuals and in linking perceptual representations of faces and voices to stored person-specific knowledge (Quiroga et al., 2005; Weibert et al., 2016; Deen et al., 2021; Noad et al., 2024). The presence of greater neural synchrony in this region among Swifties is consistent with the idea that Taylor Swift is represented as a personally familiar individual with rich person-specific knowledge. The superior temporal gyrus is a well-established component of the social brain involved in processing facial expressions, voice identity, and social interactions (Saxe et al., 2004; Pitcher and Ungerleider, 2021; McMahon and Isik, 2023). Greater synchrony in these regions among Swifties may reflect more consistent and engaged processing of Taylor Swift’s expressive behaviour during live performances. This interpretation is consistent with evidence that familiarity enhances neural responses in the temporal lobe (Gobbini and Haxby, 2007; Ramon and Gobbini, 2018; Kovacs, 2020; Noad et al., 2024).

Beyond the group-level differences in neural similarity, the intersubject similarity analyses revealed that individual differences in music preference and emotional response to Taylor Swift’s music predicted neural synchrony. Similarity in music preference predicted shared neural responses specifically in the left superior temporal gyrus and temporal pole. The superior temporal gyrus is the primary cortical region for auditory processing, encompassing core auditory cortex as well as higher-order regions involved in processing speech, voice identity, and musical features (Zatorre and Salimpoor, 2013; Koelsch, 2014). The finding that participants who liked the same songs showed more similar neural responses in this region suggests that music preference modulates auditory cortical processing in a comparable manner. The involvement of anterior temporal regions suggests that music preference is not purely an auditory phenomenon, but is also associated with memory.

Similarity in the emotional response to music predicted a broader pattern of shared neural responses, spanning right superior temporal gyrus, middle and inferior frontal gyrus, cingulate cortex, insular cortex, medial occipital and subcortical structures including the putamen and caudate. This network is similar to that previously reported in studies of music-evoked emotion, including the reward and limbic circuitry engaged during peak emotional responses to music (Salimpoor et al., 2013; Koelsch, 2014; Ferreri et al., 2019). The right lateralisation of many of these effects is consistent with the well-established right-hemisphere dominance for musical processing and emotional prosody (Zatorre and Salimpoor, 2013). The engagement of visual regions in the emotional response analysis likely reflects the audiovisual nature of the stimulus, with expressive face and body movements contributing to the overall affective experience.

One alternative explanation for the observed group differences in neural similarity is that they reflect familiarity with Taylor Swift, rather than parasocial attachment. Unsurprisingly, Swifties reported much greater artist knowledge than Non-Swifties, demonstrating greater familiarity. Familiarity is known to influence the neural response across an extended network of regions across the brain (Noad et al., 2024). However, similarity in parasocial relationship strength predicted similarity in neural responses across participants, suggesting that the observed neural synchrony is associated with the degree of parasocial attachment rather than simply reflecting familiarity. Group differences could also reflect variation in music preference or emotional engagement. Consistent with this possibility, similarity in music preference and emotional responses predicted distinct patterns of neural similarity. However, parasocial relationship strength also independently predicted neural similarity, suggesting that the observed group differences are not explained by any single aspect of participants’ relationship with Taylor Swift. Rather, parasocial attachment, music preference and emotional engagement appear to jointly contribute to the observed group differences. The finding that parasocial attachment, music preference, and emotional responses each predicted patterns of neural similarity further supports the view that parasocial relationships are multidimensional constructs that emerge from the interaction of cognitive, affective, and perceptual processes.

Notably, parasocial relationships were associated with greater similarity in neural response across individuals. This finding was not inevitable. Personal experiences with a public figure are inherently idiosyncratic and could have produced increasingly divergent neural representations. Instead, stronger parasocial attachment was associated with greater neural synchrony, suggesting that shared knowledge and emotional experiences surrounding the celebrity promote convergent representations during naturalistic viewing. Whether similar neural mechanisms generalise to parasocial relationships with other public figures remains an open question. The involvement of cognitive, affective, and perceptive processes may vary depending on the nature of the public figure and the parasocial relationship.

As media consumption continues to be a primary context in which people form and maintain emotionally meaningful attachments to public figures, understanding the neural basis of parasocial relationships becomes increasingly important for understanding the social interactions in the modern world. This study shows that people who have a strong parasocial relationship with a celebrity have shared, stable representations of that person, which increases the similarity in neural activity in regions supporting person knowledge. In the words of Taylor Swift, the voxels ‘fell in synchronicity with the score’ (Swift, 2024). These findings provide direct support for theoretical accounts proposing that parasocial relationships involve the gradual accumulation of comparable person knowledge through repeated media exposure (Horton and Wohl, 1956; Giles, 2002), and suggest that they recruit the same neural processes as real interpersonal relationships.

## Acknowledgements

A big thank you to all our participants who gave up their time for this study and to the original Taylor Swift student society (@swiftsoc_uoy) for helping us recruit Swifties. We would like to thank Noah Henry for his expert advice on music psychology, along with Gitanjali Sharma, Michaela Fulton, Natasha Hallett and Lisandra Palma Baños for their help with data collection. Kira Noad was supported by a studentship from the Department of Psychology at the University of York. Finally, we would like to thank everyone at the York Neuroimaging Centre (YNiC) for their help during this project.

## Supplementary

**Table 1.**
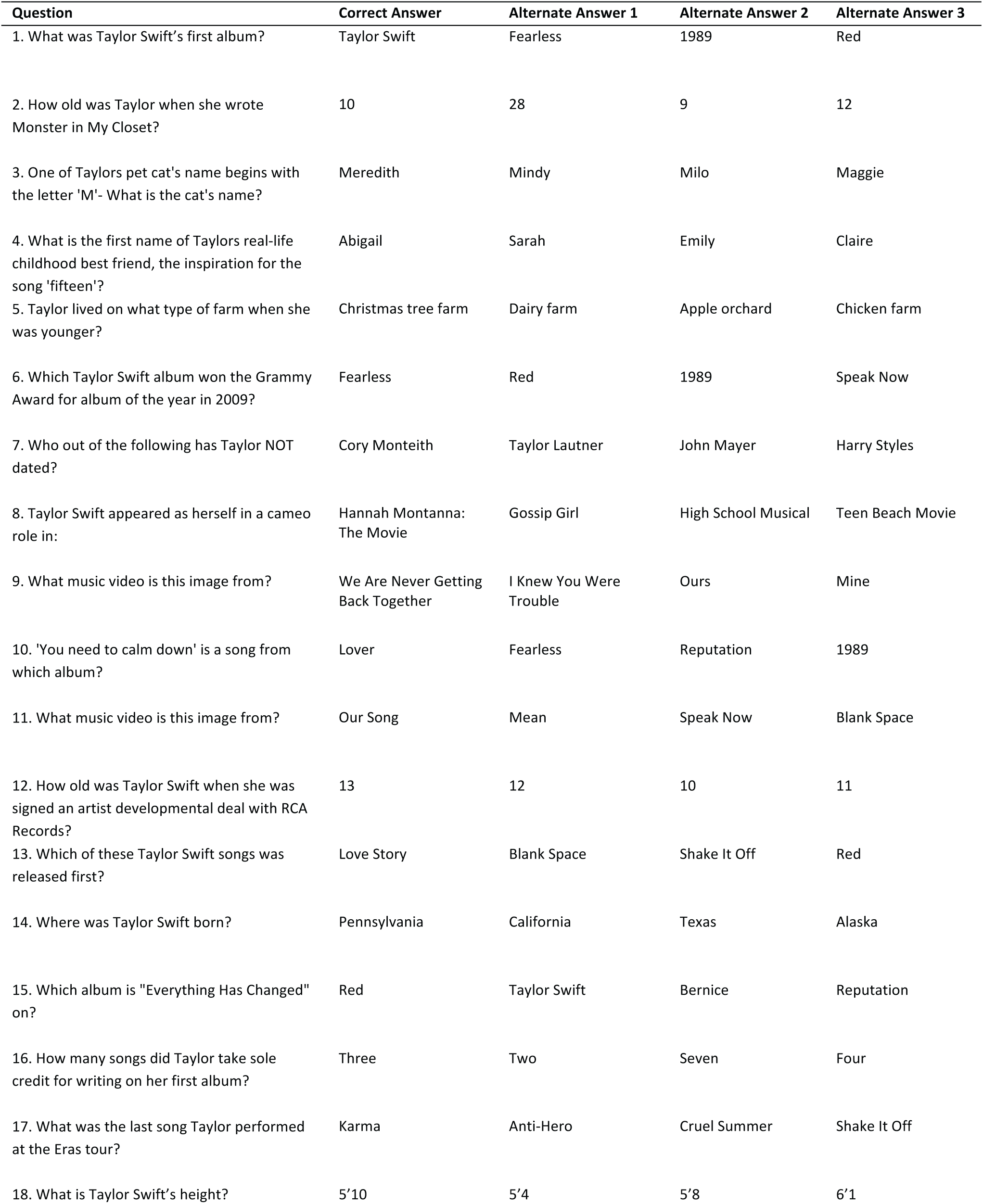
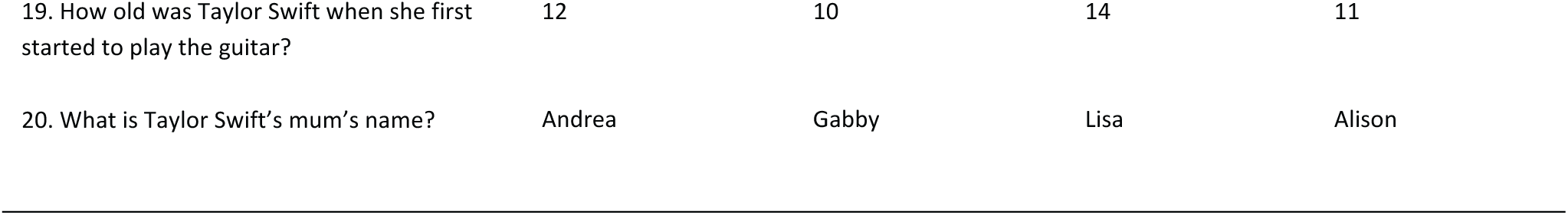
Questions used to assess knowledge of Taylor Swift. Questions were 4-alternative forced choice with one correct answer.

**Table 2.**
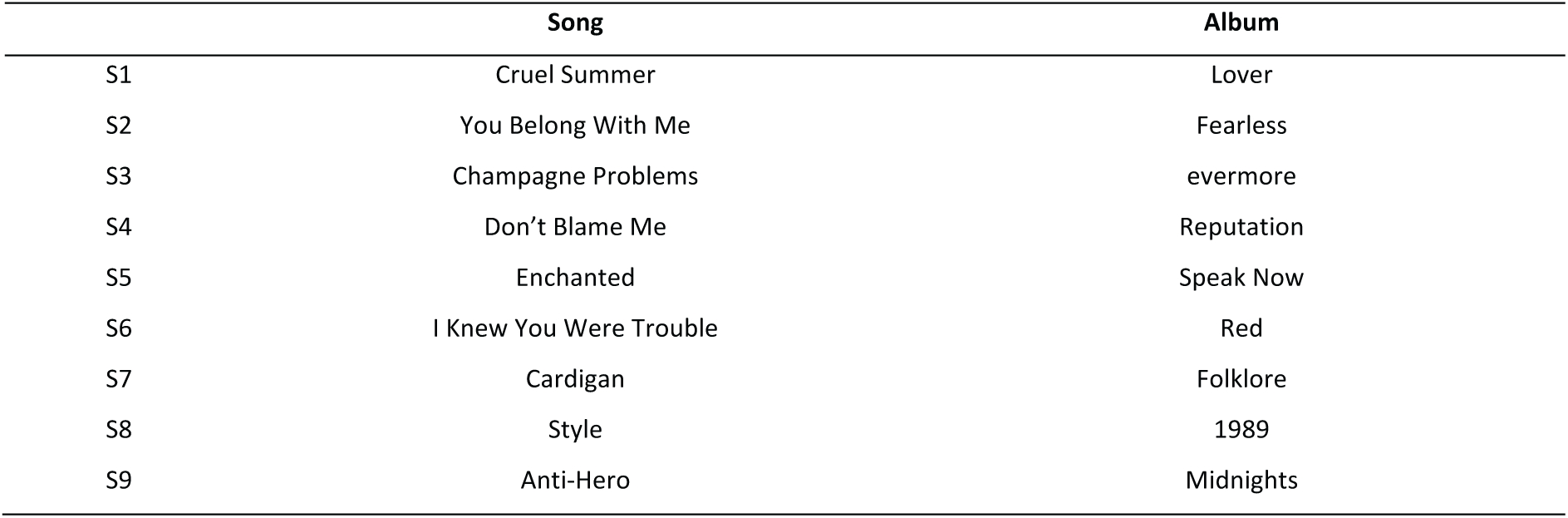
Songs played for song preference and music emotion response tasks. These songs also featured as live performances in the MRI video.

**Figure 1.**
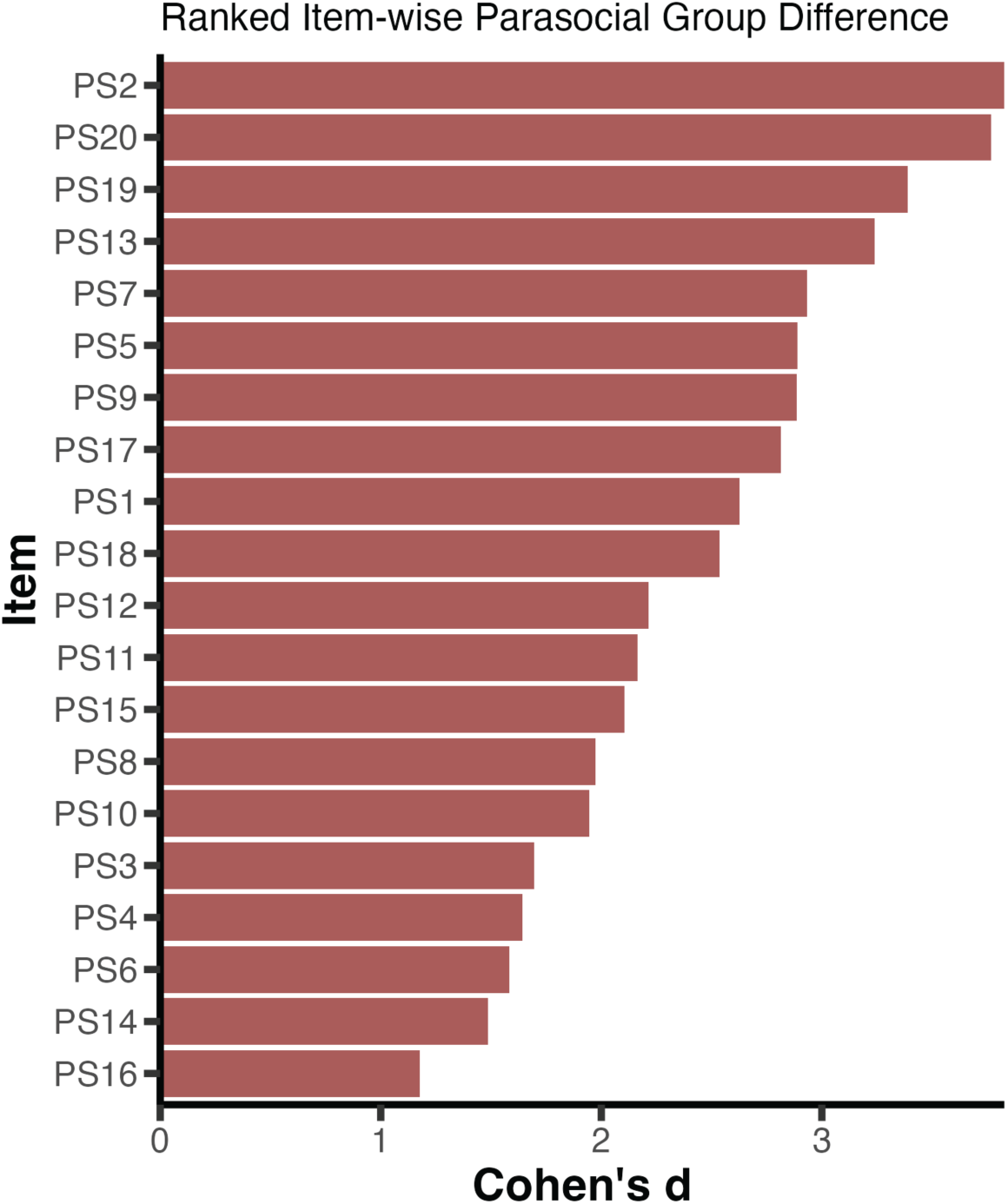
Item-wise ranking of effect sizes (Cohen’s d) of the group differences in the parasocial scale.

