## Supplementary Table and Figure for "The voxels fell in synchronicity with the score: The neural basis of parasocial relationships"

**Table 1**. Questions used to assess knowledge of Taylor Swift. Questions were 4-alternative forced choice with one correct answer.

| Question | Correct Answer | Alternate Answer 1 | Alternate Answer 2 | Alternate Answer 3 |
|---|---|---|---|---|
| 1. What was Taylor Swift’s first album? | Taylor Swift | Fearless | 1989 | Red |
| 2. How old was Taylor when she wrote Monster in My Closet? | 10 | 28 | 9 | 12 |
| 3. One of Taylors pet cat's name begins with the letter 'M'- What is the cat's name? | Meredith | Mindy | Milo | Maggie |
| 4. What is the first name of Taylors real-life childhood best friend, the inspiration for the song 'fifteen'? | Abigail | Sarah | Emily | Claire |
| 5. Taylor lived on what type of farm when she was younger? | Christmas tree farm | Dairy farm | Apple orchard | Chicken farm |
| 6. Which Taylor Swift album won the Grammy Award for album of the year in 2009? | Fearless | Red | 1989 | Speak Now |
| 7. Who out of the following has Taylor NOT dated? | Cory Monteith | Taylor Lautner | John Mayer | Harry Styles |
| 8. Taylor Swift appeared as herself in a cameo role in: | Hannah Montanna: The Movie | Gossip Girl | High School Musical | Teen Beach Movie |
| 9. What music video is this image from? | We Are Never Getting Back Together | I Knew You Were Trouble | Ours | Mine |
| 10. 'You need to calm down' is a song from which album? | Lover | Fearless | Reputation | 1989 |
| 11. What music video is this image from? | Our Song | Mean | Speak Now | Blank Space |
| 12. How old was Taylor Swift when she was signed an artist developmental deal with RCA Records? | 13 | 12 | 10 | 11 |
| 13. Which of these Taylor Swift songs was released first? | Love Story | Blank Space | Shake It Off | Red |
| 14. Where was Taylor Swift born? | Pennsylvania | California | Texas | Alaska |
| 15. Which album is "Everything Has Changed" on? | Red | Taylor Swift | Bernice | Reputation |
| 16. How many songs did Taylor take sole credit for writing on her first album? | Three | Two | Seven | Four |
| 17. What was the last song Taylor performed at the Eras tour? | Karma | Anti-Hero | Cruel Summer | Shake It Off |
| 18. What is Taylor Swift’s height? | 5’10 | 5’4 | 5’8 | 6’1 |

| | | | | |
|---|---|---|---|---|
| 19. How old was Taylor Swift when she first started to play the guitar? | 12 | 10 | 14 | 11 |
| 20. What is Taylor Swift’s mum’s name? | Andrea | Gabby | Lisa | Alison |

**Table 2.** Songs played for song preference and music emotion response tasks. These songs also featured as live performances in the MRI video.

| | **Song** | **Album** |
|---|---|---|
| S1 | Cruel Summer | Lover |
| S2 | You Belong With Me | Fearless |
| S3 | Champagne Problems | evermore |
| S4 | Don’t Blame Me | Reputation |
| S5 | Enchanted | Speak Now |
| S6 | I Knew You Were Trouble | Red |
| S7 | Cardigan | Folklore |
| S8 | Style | 1989 |
| S9 | Anti-Hero | Midnights |

**Figure 1.** Item-wise ranking of effect sizes (Cohen’s d) of the group differences in the parasocial scale.

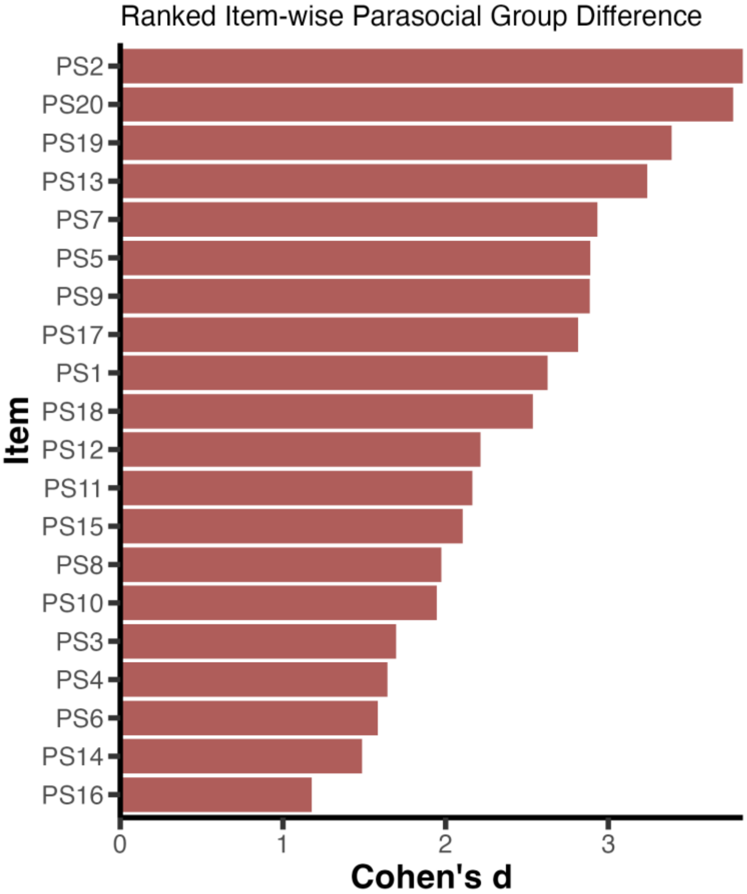
